# Annexin A1-S100A11 complexes regulate ARF6-endosome to ER proximity and extracellular large microvesicle biogenesis

**DOI:** 10.64898/2026.12.15.774378

**Authors:** Alex Boomgarden, Disha Mitra, Aarushi Bute, Veronica Dougherty, Hannah Matsumoto, Charles Sander, Anna Wenninger, Christopher Patzke, Jeffrey S. Schorey, Crislyn D’Souza-Schorey

## Abstract

Large microvesicles, a subclass of larger extracellular vesicles originating from the plasma membrane, encapsulate molecular cargoes such as proteins and nucleic acids. Their release from cells may serve to facilitate paracrine signaling, carry decoys, or expel waste in both physiological and pathological microenvironments. Consequently, there is considerable interest in understanding the mechanisms underlying microvesicle biogenesis. Here we show that S100A11, a member of the S100 family of calcium-binding proteins, is localized proximal to the microvesicle cargo proteins, annexin A1 and ARF6, within membrane blebs and shed microvesicles. Furthermore, S100A11 and annexin A1 are also found in regions of close apposition between ARF6-endosomes and the ER. Cellular depletion of S100A11 reduced the proximity of ARF6-endosomes to the ER. This was accompanied by a pronounced decrease in the signaling events that drive actomyosin-based microvesicle release, and by a reduction in RNA content per microvesicle, with little to no appreciable change in the levels of microvesicle proteins. Conversely, enhancing the interaction between S100A11 and annexin A1 increased ARF6-endosome:ER proximity and was accompanied by increased microvesicle release and increased RNA loading. These findings provide new insights into the cellular mechanisms underlying the biogenesis and cargo loading of large microvesicles and establish a link between the organization of inter-organelle contacts and the formation of large extracellular vesicles.

## Introduction

A diverse range of cells release membrane-bound vesicles referred to as extracellular vesicles [1]. Extracellular vesicle (EV) biology is a rapidly advancing, multifaceted discipline focused on elucidating the mechanisms of cellular communication in both homeostatic tissue function and disease. EVs facilitate cargo exchange and signaling, act as decoys in processes such as immune evasion, and serve as a mechanism for cellular waste expulsion [2, 3]. Understanding the biogenesis of EVs is fundamentally significant, as EVs enable cells to selectively package and transport bioactive molecules—including proteins, lipids, and nucleic acids—to recipient cells. This mechanism facilitates both local communication within the donor cell’s immediate vicinity and long-distance signaling throughout the body via biofluids [2, 4–6]. Although EVs are essential for physiological function, aberrant EV-mediated signaling is implicated in numerous pathologies, including cancer, cardiovascular disease, neurological disorders, and infectious diseases [5, 7]. Not surprisingly, EVs are being investigated as vehicles for drug delivery and their molecular cargo as potential biomarkers [8, 9]. Additionally, regulators of EV biogenesis and/or function present potential therapeutic targets [10, 11].

Multiple EV subtypes of varying sizes have been identified [12]. The most recent MISEV (Minimal Information for Studies of Extracellular Vesicles) guidelines recommends an EV classification based on vesicle size [13]. Specifically, an EV with a diameter of less than 200 nm is designated as a small EV (sEV) whereas an EV exceeding this threshold is termed a large EVs (L-EV). Furthermore, EVs may be classified by their cellular compartment of origin, resulting in two primary subtypes: exosomes and ectosomes. Exosomes, which measure 50–80 nm in diameter, arise from late endosomal multivesicular bodies (MVBs) that fuse with the plasma membrane, releasing intraluminal vesicles (ILVs). In contrast, ectosomes originate from the outward budding and pinching of the plasma membrane, subsequently shedding into the extracellular space. Ectosomes exhibit a broad range of sizes, and their formation appears to be contingent upon the cell state or cell type [3]. This EV category encompasses the 80 to 100nm ARRDC1-mediated microvesicles (ARMMs) and other small ectosomes in the small EV category as well as several L-EVs. The latter include large microvesicles (MVs) spanning 200nm to approximately 1µm, apoptotic bodies ranging from 1 to 5µm, and large oncosomes shed from tumor cells and exceeding 1µm in diameter. Additional large ectosome types have also been described with blebbisomes representing the largest subtype, ranging from 5 to 20 µm [14]. The biogenesis mechanisms of large ectosomes are likely similarly diverse and remain significantly less characterized than those of exosomes and small ectosomes.

Large microvesicle biogenesis, the primary focus of this study, requires actin cytoskeleton remodeling and changes in membrane phospholipids to promote plasma membrane budding followed by vesicle release from the cell surface [15]. The lipid-anchored small GTP-binding protein ARF6 (ADP ribosylation factor 6) [16] is a critical regulator of microvesicle biogenesis. By virtue of its well-established role in regulating endosomal recycling to the cell surface, ARF6 endosomes serve as a vehicle in the delivery of cytoplasmic and endosomal cargoes —select proteins, pre-miRNA and DNA—to large microvesicles forming at the cell surface [17–19]. ERK activation downstream of ARF6 signaling activates MLCK, increasing phospho-MLC and actomyosin contractility at the budding vesicle neck to pinch and release microvesicles. [20–22]. The formation of large microvesicles appears to be co-opted in tumor cells, where they have been most extensively studied and are frequently termed tumor-derived microvesicles (TMVs). Notably, the release of TMVs and other large extracellular vesicles, such as large oncosomes, occurs in tumor cells exhibiting high blebbing activity as they acquire metastatic “amoeboid” phenotypes [23, 24]. In fact membrane blebs in amoeboid cells have been demonstrated to serve as signaling hubs and facilitators of cellular motility [25, 26]. Shed tumor microvesicles (TMVs) facilitate the horizontal transfer of molecular cargo between cells within the tumor microenvironment and are implicated in processes such as embryo implantation and tumor cell invasion [27–30]. Furthermore, the detection of large EVs in clinical body fluids underscores their potential clinical utility [17, 31–33].

In addition to ARF6, annexin A1 has also been identified as a bona fide cargo on microvesicles [34]. Annexin A1 is a Ca^+2^-regulated, phospholipid-binding protein implicated in multiple oncogenic signaling pathways [35, 36]. Its N-terminal region enables cell membrane association and ligand binding [37, 38]. In this study, we sought to gain further insights into microvesicle biogenesis by investigating this population of large EVs for the presence of known binding partners associated with established microvesicle proteins. Among these partners, S100A11, a Ca^2+^-binding protein [39], is known to interact with annexin A1. We demonstrate that S100A11 localizes in proximity to annexin A1 and ARF6 on plasma membrane blebs and released microvesicles. Cellular depletion of S100A11 significantly reduces microvesicle release. Within the cell body, annexin A1 and S100A11 are present where ARF6-positive endosomes are closely apposed to ER tubules, and S100A11 is required to maintain this apposition. Enhancing the annexin A1–S100A11 interaction increases the proximity between ARF6 and the ER and correlates with upstream signaling events governing actomyosin-mediated vesicle scission. Consequently, the proximity between ARF6-endosomes and the ER dictates both the quantity of microvesicles released and the RNA content per vesicle. These findings identify S100A11 as a regulator of ARF6-endosome–ER proximity and link the organization of inter-organelle contacts to the biogenesis and cargo composition of nascent microvesicles forming at the cell surface.

## Results

### S100A11 is proximal to annexin A1 and ARF6 in TMVs

Annexin A1 is a bona fide cargo on large ARF6-positive microvesicles [18, 34]. S100A11, known to regulate endosomal sorting pathways, binds and functions alongside annexin A1 in cells [40, 41]. Confocal immunofluorescence microscopy revealed punctate S100A11 labeling in regions of outward membrane blebbing in addition to the cytoplasm in the invasive melanoma cell line, LOX (Figure 1A). To examine the spatial distribution of S100A11 relative to annexin A1 and ARF6 we labeled for S100A11 and ARF6 in cells expressing annexin A1-GFP (Figure 1B, Supplementary figure 1A-B). Membrane blebs at the cell surface contained ARF6, annexin A1 and S100A11. This closely juxtaposed distribution of ARF6, S100A11 and annexin A1 in plasma membrane blebs as well as in released EVs and the cell body was observed in other tumor cell lines including MDA-MB-468, an invasive breast cancer cell line, and OVCAR-3, a high-grade serous ovarian adenocarcinoma cell line (Figure 1B-D; Supplementary figure 1 C-D).

**Figure 1.**
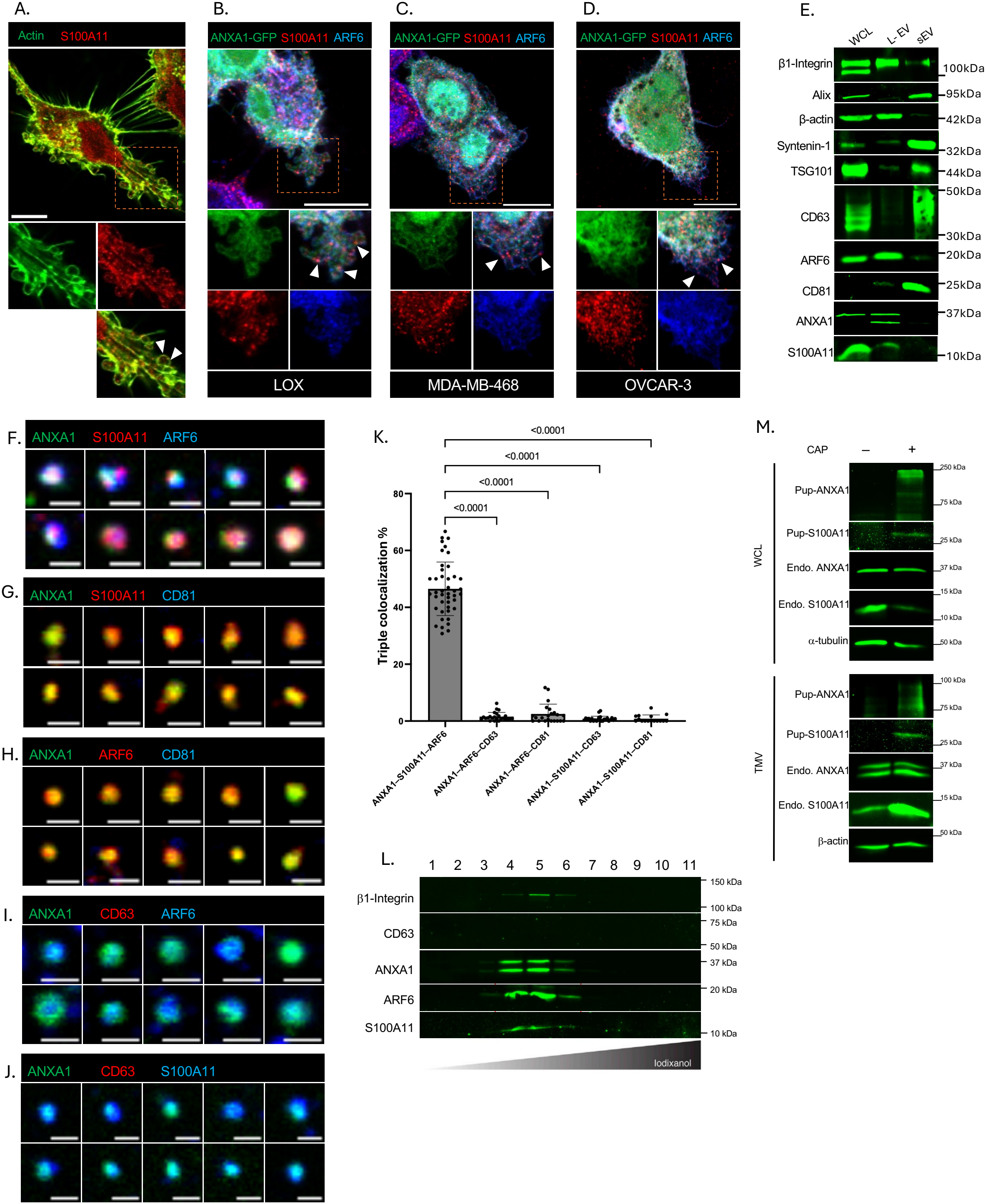
S100A11 localizes in proximity to Annexin A1 (ANXA1) and ARF6 at cell surface blebs and TMVs. **A.** LOX cells were fixed and processed for confocal microscopy to examine the intracellular localization of S100A11 and actin. S100A11 puncta are observed in budding membranes at the cell surface. Scale bar, 10µm. Magnified views of boxed regions are shown. **B-D.** LOX, MDA-MB-468 and OVCAR-3 cell lines expressing annexin A1-GFP were fixed and processed for confocal microscopy. Scale bar, 15µm. Magnified views of boxed regions are shown. Arrowheads point to juxtaposed distributions of S100A11, ARF6, and annexin A1-GFP within budding TMVs. Closely apposed punctate distributions of these proteins in the perinuclear region are also observed. **E.** Whole-cell lysates (WCL), and fractions enriched in large extracellular vesicles (L-EVs/TMVs) and small extracellular vesicles isolated from LOX cells were subjected to SDS-PAGE and analyzed by Western blotting for the indicated proteins. **F–J.** Representative confocal immunofluorescence images of isolated TMVs showing annexin A1, S100A11, ARF6, CD81, or CD63 in the indicated combinations. Scale bar, 1 µm. **K.** Quantification of triple colocalization of the indicated markers in TMVs using the EVAnalyzer plugin in Fiji. Triple colocalization is expressed as a percentage relative to the total number of annexin A1-positive fluorescent objects. For each marker combination, 4–20 microscopy fields per independent TMV preparations were analyzed across 3 independent preparations. Individual data points represent individual microscopy fields. Data are presented as means ± SD. Statistical analysis was performed using the mean field percentages from three independent TMV preparations (n = 3) using one-way ANOVA followed by Dunnett’s multiple comparisons test. **L.** Iodixanol density gradient fractionation of TMV pellet. Individual gradient fractions were lysed and separated by SDS-PAGE and indicated proteins were analyzed by western blotting. **M.** Post pupylation-based interaction tagging in LOX^PafA/PupE^ cells. TMV lysates and whole cell lysates (WCL) were subjected to SDS-PAGE and probed for annexin A1 and S100A11 by western blotting. Endogenous and pupylated proteins were detected in both fractions. Images (A–D, F-J) and immunoblots (E, L and M) are representative of at-least 3 independent experiments.

To examine the distribution of S100A11 within EVs, we performed serial centrifugations on conditioned LOX cell culture media to enrich sEV and L-EV populations. Separation of these populations was verified via flow cytometry and western blotting for various EV marker proteins (Figure 1E). S100A11 was detected in the L-EV fraction but was absent in sEV fractions containing exosome markers including CD63, TSG101 and Alix. Isolated L-EVs were plated onto glass coverslips and individual vesicles were imaged via confocal immunofluorescence microscopy to assess large microvesicle proteins ARF6 and annexin A1 on single vesicles in conjunction with S100A11, CD63, and CD81. Colocalization analysis using EVAnalyzer, a Fiji plugin developed for the detection and quantitative characterization of individual EVs [42] revealed that most vesicles containing annexin A1 and/or ARF6 also labeled for S100A11, whereas staining for CD63 and CD81 in these vesicle fractions was negligible (Figures 1F–K), supporting the distinction between these plasma membrane-derived vesicles and endosome-derived EVs. The single vesicle studies reinforce prior evidence that the biogenesis of ARF6-positive TMVs is independent of late endosomal trafficking machinery such as VAMP-7, as these vesicles are completely devoid of such regulators [17, 20]. Examination of additional microvesicle cargoes, such as β1-integrin, confirmed the presence of S100A11 on ARF6-positive vesicles (Supplementary 1E-G).

To further establish the identity of the S100A11-containing vesicles, the L-EV fraction was further resolved on a high-resolution iodixanol gradient as previously described [43]. S100A11 co-fractionated with ARF6 and annexin A1 in fractions 4 and 5 (Figure 1L), which produced a large-angle light scatter profile comparable to that of silica beads 300–800 nm in diameter. Together with the single-vesicle labeling above, the coincidence of S100A11 with MV cargoes ARF6 and annexin A1 at this buoyant density indicates that S100A11 resides on ARF6-positive large microvesicles. Given previous ultrastructural morphological studies [20] alongside the characterization described here, we refer to this large EV population as TMVs or large tumor microvesicles. We note that in addition to full-length annexin A1, the cleaved form of the protein is also present in TMVs, suggesting calpain-dependent processing [44] although calpain inhibition did not impact TMV release (Supplementary figure 1H-J).

We next asked whether these proteins are in molecular proximity in TMVs. We employed pupylation-based interaction tagging (PUP-IT), a proximity-tagging methodology in which the prokaryotic enzyme PafA facilitates the ligation of Pup, a small peptide, to proteins in its vicinity [45]. LOX melanoma cells were transduced with lentiviral particles encoding ARF6-PafA and PupE/bio-DE28, (LOX^PafA/PupE^ cells) and PupE modification of annexin A1 and S100A11 in cells and TMVs was examined. Pupylation of annexin A1 and S100A11 in both whole-cell and TMV lysates following the expression of ARF6-PafA and PupE supports (Figure 1M) the contention that annexin A1 and S100A11 are in molecular proximity to ARF6 and that their pupylated forms are incorporated into TMVs.

### S100A11 knockdown attenuates TMV release

To determine whether S100A11 has a functional role in TMV biogenesis, we first assessed the effect of cellular depletion of S100A11 on TMV release. For these studies, LOX cells were infected with lentivirus encoding GFP-tagged S100A11-shRNAs or sham-shRNAs. Stable knockdown (KD) of S100A11 was confirmed by immunofluorescence microscopy and western blotting (Supplementary figure 2A-B). Upon confirming that mock-transfected LOX cells, and LOX cells depleted of S100A11 (LOX^S100A11-KD^) displayed indistinguishable growth patterns (Supplementary figure 2C), TMV particle release from both cell lines was examined using an equivalent number of cells. TMVs isolated from cell culture media were analyzed by flow cytometry, which revealed a marked reduction in TMV particle release from LOX^S100A11-KD^ cells (Figure 2A-B). The size distribution of shed TMVs was unaltered by S100A11 depletion indicating that the reduction in particle number reflects fewer vesicles rather than a shift in vesicle dimensions. This phenotype was not melanoma specific, as similar effects on TMV shedding upon S100A11 depletion were observed in the breast cancer cell line MDA-MB-468 (Supplementary figure 2D-E). Re-introduction of wild type S100A11 protein expression in S100A11-depleted cells rescued the deficient phenotype and restored TMV release, supporting that the phenotype reflects loss of S100A11 (Figure 2C, D). Taken together, these findings indicate that S100A11 is required for efficient TMV release.

**Figure 2.**
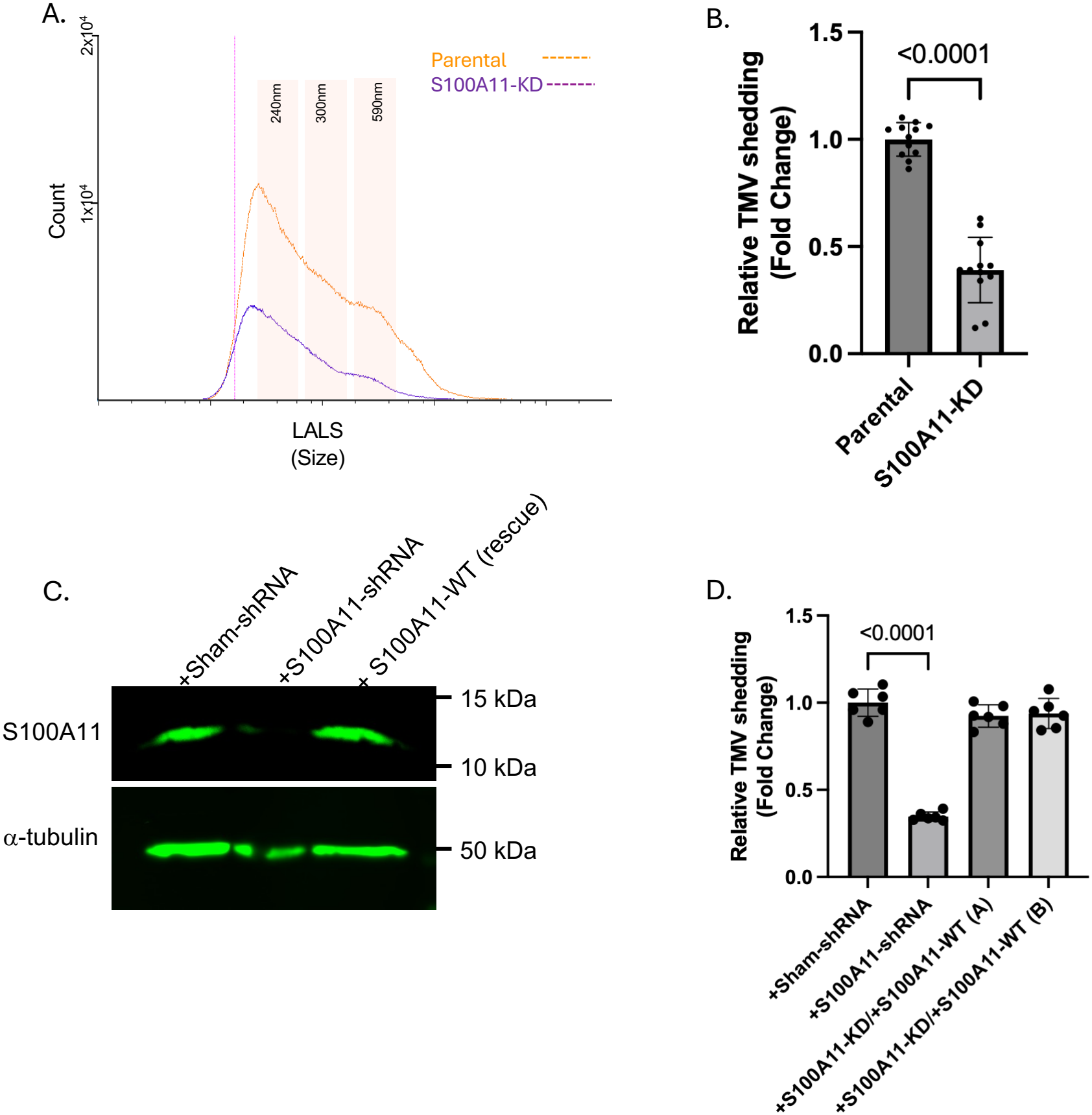
S100A11 knockdown reduces TMV release. **A.** TMVs from LOX-S100A11-shRNA (purple) and LOX-Parental (orange) were isolated and analyzed by flow cytometry. Data is displayed as a histogram and demonstrate a marked reduction in TMVs shed from LOX-S100A11-shRNA cells. **B.** TMVs assessed by flow cytometry were quantified and data presented as means ± SD. Particle counts were normalized relative to parental cells. Each data point represents an independent TMV preparation (n = 12). Statistical significance was determined using a two-tailed paired t-test. **C.** S100A11 expression in LOX-S100A11-shRNA cells and S100A11-WT rescue cells was assessed by western blotting. **D.** TMVs from equal numbers of LOX-Sham-shRNA, S100A11-shRNA, and S100A11-shRNA/+S100A11-WT rescue cells (A and B) were isolated and analyzed by flow cytometry. TMVs were quantified and data presented as means ± SD. Particle counts were normalized relative to LOX-Sham-shRNA cells. Each data point represents an independent TMV preparation (n = 6). Statistical significance between LOX-Sham-shRNA and S100A11-shRNA cells was determined using a two-tailed paired t-test. The histogram in A and immunoblot in C are representative of 3 independent experiments.

### S100A11 is required for the close apposition of ARF6 and ER membranes

The morphological findings in Figure 1 also revealed S100A11 decorating reticular ARF6 membranes, particularly within the perinuclear region. Further examination of annexin A1 and S100A11 showed their juxtapositioning with BAP31-labeled endoplasmic reticulum (ER) membranes (Figure 3A). Contacts between the ER and other organelles, including endosomal compartments, have been described in a range of settings [46, 47]. Common to these sites is a close apposition of the two membranes without fusion, which permits coordination of molecular activities while preserving the composition of each compartment. We asked whether ARF6-positive intracellular compartments were proximal to the ER. Using 3D direct stochastic optical reconstruction microscopy (dSTORM), which provides a resolution of ≤20 nm in the lateral (xy) plane [48, 49], we observed ARF6 fluorescent “blinks” decorating the ER tubules labeled for the ER marker, calreticulin (Figure 3B). Three-color STORM imaging showed S100A11 labeling juxtaposed between ARF6-postive and BAP31-labeled membranes (Figure 3C). Additional labeling showed annexin A1-S100A11 alongside BAP31-positive membrane (Figure 3D).

**Figure 3.**
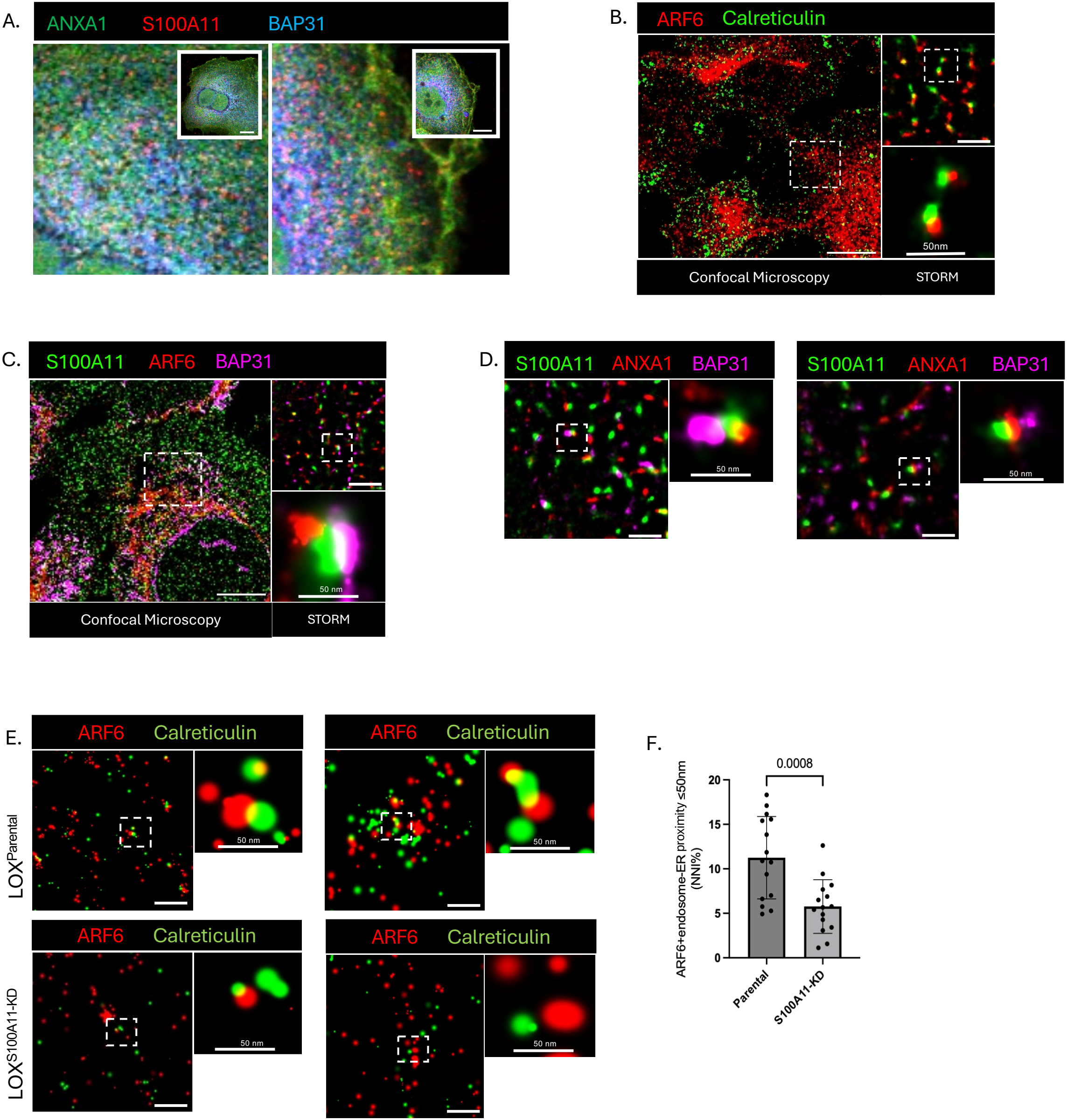
Annexin A1-S100A11 regulates proximity between ARF6-positive endosomes and the ER. **A.** Scanning confocal microscopy demonstrated juxtaposed distributions of annexin A1 (ANXA1), S100A11, and BAP31 within the perinuclear cytoplasm and extending towards the cell periphery. Magnified views of the perinuclear regions are shown, with the whole cell shown in the inset. Scale bar, 10 μm. **B.** Two-color dSTORM image of ARF6-endosomes (ARF6) and ER (calreticulin). LOX cells were fixed, immunolabeled for proteins indicated and imaged in parallel by confocal microscopy (left) and STORM (right). **C.** Three-color dSTORM image of S100A11, ARF6-endosomes (ARF6) and the ER (BAP31). **D.** Three-color dSTORM image of annexin A1, S100A11 and the ER (BAP31). **E.** Representative two-color dSTORM image of ARF6-endosomes (ARF6) and the ER (calreticulin) in LOX parental and S100A11-KD cells. **F.** Quantification of ARF6–ER proximity using nearest-neighbor distance analysis of 3D dSTORM reconstructions, defined as the percentage of ARF6 localizations within 50 nm (≤50 nm) of the nearest calreticulin localization. Each data point represents an individual cell (15 cells per condition across three independent experiments). Data are presented as means ± SD. The p value was determined using a two-tailed unpaired Welch’s t-test. Scale bars in confocal images (A–C), 10 µm; scale bars in dSTORM images (B–E), 0.5 µm (overviews) and 0.05 µm (magnified views). Images in A–E are representative of 3 independent experiments.

We next investigated if S100A11 depletion affected ARF6-endosome ER proximity. Because these measurements derive from antibody-based dSTORM, in which the fluorophore localizations are displaced relative to the underlying proteins by approximately 30 nm owing to the size of the primary and secondary antibodies [50] we set the analysis window at 50 nm to capture the range over which protein–protein associations can be detected with conventional antibody labeling. Using an algorithm that measures nearest-neighbor distances, we found that the fraction of ARF6 localizations lying within 50 nm of calreticulin was markedly lower in S100A11-depleted cells than in control cells (Figure 3E, F). Thus, S100A11 depletion reduces ARF6–ER proximity, and this reduction accompanies the decrease in TMV shedding described above.

### Enhancing Annexin A1-S100A11 interaction promotes TMV biogenesis

Given that S100A11 depletion reduced ARF6–ER proximity, which correlated with decreased TMV formation, we asked whether enhancing the annexin A1–S100A11 interaction would have the opposite effect. Phosphorylation at Serine 5 (S5) in the N-terminal domain of annexin A1 by TRPM7/ChaK1 sterically hinders annexin A1 binding to S100A11 [39]. As such, the non-phosphorylatable annexin A1 mutated at Serine 5 (Annexin A1-S5A) would be expected to show enhanced binding to S100A11. We generated LOX cells expressing GFP-tagged annexin A1-S5A or wild-type annexin A1 (annexin A1-WT) (Supplementary figure 3A) and evaluated the association with S100A11 directly by co-immunoprecipitation. Recovery of S100A11 with immunoprecipitated annexin A1-GFP was greater from annexin A1-S5A cells than from annexin A1-WT cells (Figure 4A), confirming an enhanced association with the S5A mutant. Consistent with this, fractionation of these cells into membrane and cytosolic pools revealed increased S100A11 in the membrane fraction of annexin A1-S5A cells relative to annexin A1-WT (Figure 4B); fraction enrichment was verified using GAPDH and Rho-GDI as cytosolic markers and N-cadherin and Na+/K+-ATPase as membrane markers.

**Figure 4.**
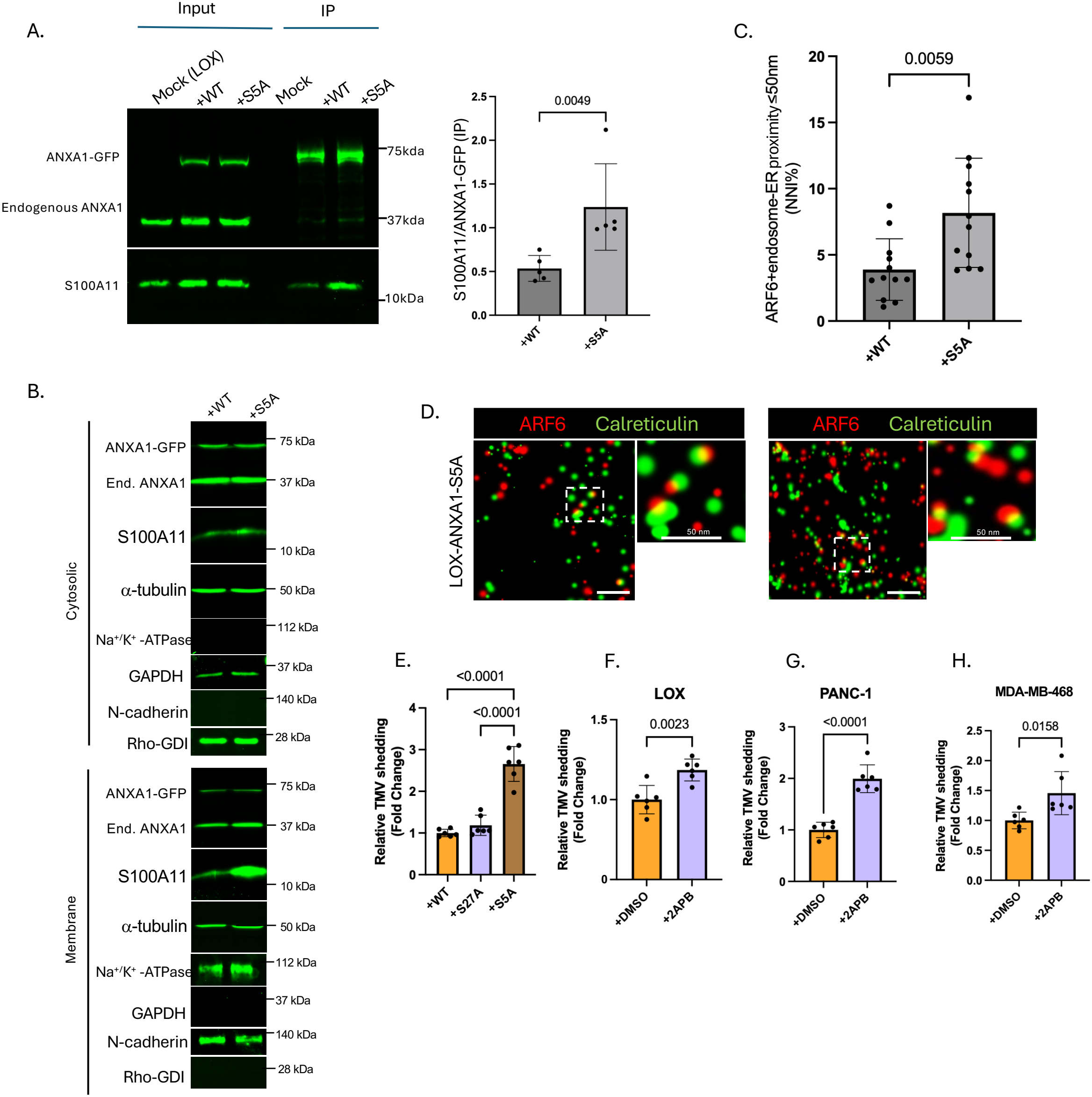
Annexin A1-S5A expression enhances S100A11 association and is accompanied by increased ARF6–ER proximity and TMV release. **A.** Co-immunoprecipitation of S100A11 with annexin A1-GFP WT and S5A from LOX cell lysates using GFP-Trap magnetic agarose beads. Parental LOX cells lacking GFP-tagged annexin A1 served as a negative control (Mock). Densitometric quantification of co-immunoprecipitated S100A11 normalized to the corresponding immunoprecipitated annexin A1-GFP is shown. Each data point represents an independent biological replicate (n =5). Data are presented as means ± SD. The p value was determined using a two-tailed paired t-test. **B.** Cytosolic and membrane fractions of LOX cells expressing wild-type annexin A1 or annexin A1-S5A were subjected to SDS-PAGE and analyzed by western blotting for the indicated proteins. Compartmental markers were included to assess fraction enrichment. **C.** Quantification of ARF6–ER proximity using nearest-neighbor distance analysis of 3D dSTORM reconstructions, defined as the percentage of ARF6 localizations within ≤50 nm of the nearest calreticulin in LOX cells expressing either wild type annexin A1 or annexin A1-S5A. Each data point represents an individual cell (n = 12 cells per condition across 3 independent experiments). Data are presented as means ± SD. The p value was determined using a two-tailed unpaired Welch’s t-test. **D.** Representative two-color dSTORM images of ARF6-endosomes (ARF6) and the ER (calreticulin) in cells expressing annexin A1-S5A. Scale bars, 0.5 µm (overviews) and 0.05 µm (magnified views). **E.** Annexin A1-S5A expression increases TMV release. TMVs released into the conditioned medium from equal numbers of LOX cells expressing annexin A1-WT, annexin A1-S27A, and annexin A1-S5A were isolated, quantified by flow cytometry. Particle counts were normalized relative to annexin A1-WT cells. Each data point represents an independent TMV preparation (n = 6). Data are presented as means ± SD. **F-H.** 2-APB enhances TMV release. TMVs isolated from equivalent cultures of DMSO-treated and 2-APB-treated LOX (F), PANC-1 (G), and MDA-MB-468 (H) were quantified by flow cytometry. Particle counts were normalized relative to the corresponding DMSO-treated controls. Data in E–H are presented as means ± SD. Each data point represents an independent TMV preparation (n = 6). P values were determined using ordinary one-way ANOVA followed by Tukey’s multiple comparisons test (E) and two-tailed unpaired t-tests (F–H). The immunoblots in A and B and images in D are representative of 3 independent experiments.

We next assessed the effect of S5A expression on ARF6–ER proximity. Nearest-neighbor distance measurements showed a marked increase in the fraction of ARF6 localizations proximal to the ER in annexin A1-S5A cells (Figure 4C), with representative dSTORM images shown in Figure 4D. TMVs isolated from equivalent numbers of cells and analyzed by flow cytometry revealed significantly higher TMV release from annexin A1-S5A cells than from cells expressing annexin A1-WT (Figure 4E), whereas annexin A1-S27A, which is defective in PKC phosphorylation [51] had little to no effect on TMV release (Figure 4E).

To complement the above studies, we asked whether inhibiting Ser5 phosphorylation pharmacologically would reproduce this effect. LOX cells were treated with 10 µM 2-aminoethoxydiphenyl borate (2-APB), an inhibitor of TRPM7/ChaK1 [52] or an equivalent of DMSO for 24 h. 2-APB increased TMV release from LOX cells, and the same effect was obtained in MDA-MB-468 and in PANC-1, a human pancreatic cancer cell line (Figure 4F-H). That a genetic mutant preventing Ser5 phosphorylation and pharmacological inhibition of the kinase acting at Ser5 both enhance TMV release, and that the pharmacological effect holds across three tumor types of distinct tissue origin, strengthens the link between annexin A1 Ser5 phosphorylation and TMV release. We note, however, that 2-APB has targets besides TRPM7, so its effect cannot be attributed specifically to loss of annexin A1 Ser5 phosphorylation; the effect of S5A mutant expression is the basis for that contention. Taken together, these findings indicate that the annexin A1–S100A11 interaction governs the degree of ARF6–ER apposition, and that across both loss- and gain-of-function conditions the extent of this proximal distribution correlates with TMV release.

### S100A11 depletion reduces RNA loading of microvesicles and attenuates signaling upstream of actomyosin contraction during TMV formation

We next asked whether the annexin A1–S100A11 complex influences the cargo carried by individual TMVs, in addition to the number of vesicles released, by assessing protein and RNA levels in vesicles shed from S100A11-depleted cells. Despite reduced TMV release from LOX^S100A11-KD^ cells we were able to harvest sufficient TMVs to allow for protein and RNA analysis per TMV. Quantification of total protein in equivalent numbers of TMVs from LOX parental and LOX^S100A11-KD^ cells using a bicinchoninic acid (BCA) assay revealed no appreciable difference in protein content per TMV (Figure 5A), although there was a reduction in total protein commensurate with decreased TMV output (Supplemental figure 4A). We also observed no appreciable difference in the expression of known TMV proteins such as β1-integrin, annexin A1, ARF6, and MHC class I in equivalent amounts of TMV lysates from LOX parental and LOX^S100A11-KD^ cells (Supplemental figure 4B). In contrast, the amount of RNA per vesicle was consistently reduced by ∼30-35% in TMVs released from LOX^S100A11-KD^ cells relative to the parent cell-derived TMVs (Figure 5B). We assessed the RNA profiles in TMVs and observed that there was no noticeable change to RNA in TMVs upon S100A11 depletion (Figure 5C). In contrast, RNA content per TMV from annexin A1-S5A expressing cells was increased relative to TMVs from cells expressing wild-type annexin A1, with no appreciable difference in the protein level or markers of known TMV proteins (Figure 5D-E, Supplemental Figure 4C). Similar to S100A11 depletion, there was no noticeable change in the RNA size profiles in TMVs (Figure 5F) or vesicle size (Supplementary figure 4D) upon S5A mutant expression. Thus, the reduction in RNA loading is not a secondary consequence of fewer vesicles being released, nor is it explained by a general change in vesicle size.

**Figure 5.**
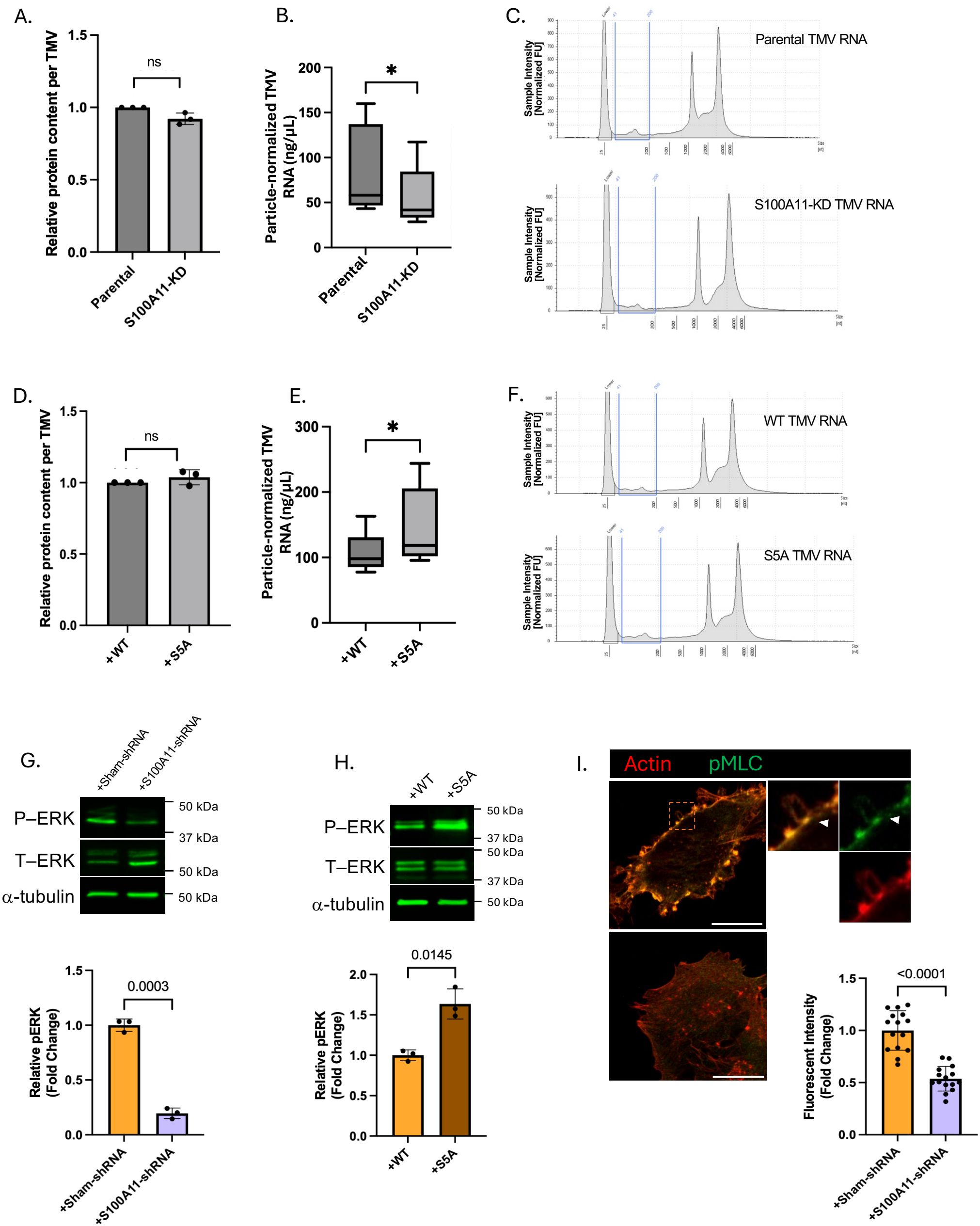
S100A11-Annexin A1 complexes regulate RNA loading of TMVs and are associated with signaling events underlying actomyosin-based contraction during TMV formation. **A.** Quantification of protein content of equivalent numbers of TMVs isolated from LOX parental and S100A11-KD cells using the bicinchoninic acid (BCA) assay. **B.** RNA isolated from equivalent numbers of TMVs shed from LOX and LOX^S100A11-KD^ cells was quantified using the QuantiFluor® RNA System (Promega). **C**. Representative TapeStation profiles displaying TMV-associated RNA separated by size. **D.** Quantification of protein content of equivalent numbers of TMVs isolated from LOX cells expressing annexin A1-WT or annexin A1-S5A using the bicinchoninic acid (BCA) assay. **E.** Total RNA recovered from equivalent numbers of TMVs isolated from annexin A1 WT and annexin A1 S5A mutant -expressing cells were quantified using the QuantiFluor® RNA System. **F.** Representative TapeStation profiles displaying TMV-associated RNA separated by size. **G-H.** LOX cells expressing either sham-shRNA or S100A11-shRNA (G), and annexin A1-WT or annexin A1-S5A (H), were probed for ERK and phospho-ERK by western blotting. Densitometric quantification of relative ERK phosphorylation is shown. **I.** LOX cells transduced with sham-shRNA or S100A11-shRNA were fixed, labeled for phospho-MLC (pMLC) and actin, and processed for confocal imaging. Scale bar, 10 µm. The fluorescence intensity of pMLC was quantified using Fiji software. Protein content in A and D was normalized relative to parental and annexin A1-WT-expressing LOX cells, respectively. Data in A, D and G–I are presented as means ± SD. Each data point in A, D, G and H represents an independent biological replicate (n=3). RNA quantification data in B and E are presented as box-and-whisker plots with whiskers indicating minimum and maximum values (n = 5 independent biological experiments). Each data point in I represents an individual cell (15 cells per condition across 3 independent experiments). P values were determined using two-tailed paired t-tests (A, B, D, E, G, H), and a two-tailed unpaired t-test (I). Immunoblots in G and H, TapeStation profiles in C and F, and images in I are representative of at least 3 independent experiments.

Since previous studies determined that TMV release requires actomyosin-based contraction at the necks of budding vesicles facilitated by ERK activation and MLC-phosphorylation, we examined whether S100A11 knockdown, would impact ERK activation and phospho-MLC levels. We found that LOX^S100A11-KD^ cells exhibited markedly attenuated ERK phosphorylation compared to control cells (Figure 5G). In contrast, cells expressing the S5A mutant of annexin A1 wherein annexin A1-S100A11 binding is enhanced, exhibited even higher levels of pERK (Figure 5H) relative to cells expressing wild-type annexin A1, commensurate with increased TMV release. Finally, LOX^S100A11-KD^ cells exhibited a significant reduction in phospho-MLC at the cell periphery, relative to control mock-transfected LOX cells where phospho-MLC labeling is evident at the necks of nascent TMVs (Figure 5I). Collectively, these studies place S100A11 upstream of the ERK–MLC signaling required for actomyosin contraction during TMV scission, and additionally, upstream of RNA loading.

## Discussion

This study shows that S100A11 and annexin A1 are required to maintain the close apposition of ARF6-endosomes and the endoplasmic reticulum, and that the degree of this proximity correlates with both RNA cargo loading and TMV biogenesis. These conclusions are based on the following key findings: first, using morphological and biochemical approaches we demonstrated that annexin A1 and S100A11 are present on ARF6-positive TMVs; second, super-resolution imaging revealed that ARF6 endosomes closely align along ER tubules with annexin A1 and S100A11 observed in regions of close apposition between these organelles; third, co-immunoprecipitation experiments demonstrated enhanced association of S100A11 with the annexin A1-S5A mutant relative to wild-type annexin A1, which was accompanied by increased ARF6–ER proximity, RNA content per TMV, and TMV release; and finally, depletion of S100A11 reduced ARF6 endosome-ER proximity, with a concomitant decrease in TMV-associated RNA content and downstream signaling events implicated in actomyosin contraction required for TMV biogenesis.

While the effects of S100A11 depletion on TMVs are documented, the effect of annexin A1 depletion could not be assessed in these studies, as effective knockdown in LOX cells was not achieved by several approaches (our unpublished observations). Nonetheless, the experimental evidence supports a functional relationship between ARF6-ER proximity and the formation of TMVs at the plasma membrane. Given the multiple cellular roles of annexin A1 and S100A11, the possibility that changes in ARF6–ER proximity and TMV biogenesis occur in parallel rather than through a linear causal pathway cannot be excluded. Resolving this will require an orthogonal means of disrupting ER–endosome contacts and assessing whether contact formation is sufficient for TMV biogenesis.

In addition to decreasing ARF6–ER proximity, S100A11 depletion attenuated both ERK phosphorylation and peripheral phospho-MLC, where pMLC normally marks the necks of nascent vesicles. Such a deficit would yield fewer productive scission events, consistent with the reduction in TMV number. Separately, RNA content per vesicle was decreased without a change in RNA profiles, whereas promoting the annexin A1–S100A11 interaction had the reciprocal effect. These outcomes may follow from a common upstream event or from separate branches. Notably, canonical TMV proteins were unchanged while RNA per vesicle decreased, making altered protein composition an unlikely mechanism for the reduction in vesicle release.

This study prompts questions of how such ARF6-endosome–ER contacts contribute to microvesicle formation and cargo loading. ER membrane contacts have been shown to regulate organelle positioning, perinuclear vesicle tethering, in addition to ion, lipid and cargo transfer [46, 47, 53, 54], annexin A1–S100A11 complexes at late endosome:ER contacts facilitate EGFR sorting into newly forming ILVs and permit VAP-A–ORP1L interactions that transfer cholesterol from the ER [55, 56]; VAP-A and CERT linkages likewise aid RNA transfer into forming ILVs during exosome biogenesis [57], and ER–late endosome contacts through ORP1L regulate endosomal motility, maturation state and small GTPase association [58]. Whether comparable mechanisms operate in TMV formation merit further investigation. The reciprocal changes in TMV-associated RNA content observed upon S100A11 depletion and annexin A1-S5A expression raise the possibility that the ER–endosome interface may serve as a site for RNA cargo recruitment. It is possible that while protein cargoes are delivered to sites of TMV biogenesis through endosomal recycling, RNA cargo may be recruited at the ARF6-endosome–ER interface. How annexin A1–S100A11 complexes interface with the RNA trafficking machinery, including RNA-binding proteins, lipid microdomains or cytoskeletal elements to allow local RNA enrichment, warrants future study.

The annexin and S100 family proteins have been shown to play a role in membrane repair. In this regard, Annexin A6 was shown to mediate calcium-dependent exosome secretion during plasma membrane repair [59], and annexin A2 and S100A10 form scabs at the plasma membrane during calpain-dependent repair, where calpain inhibition impairs annexin A2-containing small microvesicle secretion [60]. Our findings suggest that the involvement of annexin A1–S100A11 machinery in TMV formation is likely independent of classical membrane repair mechanisms. We showed that calpain inhibition did not alter TMV shedding and annexin A1 and S100A11 did not form ‘scabs’ at sites of TMV release and instead exhibited a punctate distribution on blebs. The cleaved annexin A1 in TMVs does point to some Ca^2+^ dependent calpain activity, and while calcium may plausibly act upstream through a localized, transient signal, we note that calcium dependence may be context-specific; for example, FLIM-FRET measurements showed comparable annexin A1 proximity to wild-type and Ca2+-binding-defective S100A11, whereas Ca2+ binding was essential for complex formation with annexin A2 [61].

Annexin A1 and S100A11 remain associated with microvesicles after release, whether as remnants of contact sites or as effectors acting on recipient cells; secreted annexin A1 and S100A11 have been implicated in signaling pathways associated with cancer and other diseases [36, 44, 62, 63]. As we learn more about contacts between membrane organelles, we can expect further insight into how organelles act in concert to promote EV biogenesis.

## METHODS

### Cell culture

The LOX melanoma cell line was a kind gift from Oystein Fodstad of Oslo University and originated from a subcutaneous xenograft of a lymph-node metastasis in a patient with metastatic melanoma [64]. The MDA-MB-468 (RRID: CVCL_0419), PANC-1 (RRID: CVCL_0480), and OVCAR-3 (RRID: CVCL_0465) cell lines were originally purchased from ATCC. LOX cells were cultured in RPMI (RPMI-1640 Gibco) supplemented with 10% FBS (Atlas Biologicals), 2mM GlutaMAX, and 100 U/mL penicillin-streptomycin (Life Technologies). LOX cells expressing wild type or mutant annexin A1 or shRNAs were maintained in complete RPMI with the addition of 200 µg/mL Hygromycin-B. LOX^-PafA/PupE^ cells were maintained in complete RPMI media with further supplementation with 300 ng/mL puromycin and 200 µg/mL hygromycin-B. OVCAR-3 cells were cultured in RPMI (RPMI-1640 Gibco) supplemented with 20% FBS (Atlas Biologicals), 2mM GlutaMAX, 0.01 mg/mL insulin, and 100 U/mL penicillin-streptomycin (Life Technologies). MDA-MB-468 cells were grown in DMEM (Gibco), supplemented with 10% FBS (Atlas Biologicals), 2mM GlutaMAX, and 100 U/mL penicillin-streptomycin (Life Technologies). PANC-1 cells were cultured in DMEM, supplemented with 10% FBS, 2 mM GlutaMAX, 1 mM Sodium Pyruvate (Gibco), and 100 U/mL penicillin-streptomycin (Life Technologies). Cells were maintained in humidified incubators at 37°C with 5% CO_2_. All cell lines were screened for mycoplasma contamination using the Myco-Sniff™ Mycoplasma PCR Detection Kit (MP Biomedicals) in accordance with the manufacturer’s instructions; all results were negative.

### Plasmids and Cell Transfections

Transient expression of annexin A1-GFP plasmids was achieved by transfection using Lipofectamine 2000 (ThermoFisher). For shRNA-mediated knockdown studies, the S100A11 targeting sequence was cloned into lentiviral expression plasmid, pLV[shRNA]-EGFP:T2A:Hygro-U6. Targeting sequence: 5’ – CAGCTAGATTTCTCAGAATTT – 3’. Scrambled sequence: 5’ – GCACTACCAGAGCTAACTCAGATAGTACT – 3’. For S100A11 rescue studies, cells were transfected with pRP[Exp]-Puro-CAG>hS100A11 and selected with 300 ng/mL puromycin. pENTR-CMV-ARF6-PafA was constructed using Gibson assembly (NEB), wherein *pafA* from *Corynebacterium glutamicum* with a flexible linker sequence was fused to the C-terminus of ARF6, upstream of the CMV promoter sequence. To generate the Tet-On PupE lentiviral plasmid, the rtTA sequence was blunt cloned into PCR-Blunt-II-Topo vector. PupE was PCR amplified from pLVX-TRE3G-BCCP-PupE-IRES-BFG and then subcloned into an entry vector using the pENTR-SD/D-TOPO Cloning Kit (ThermoFisher). The pLenti-Hygro-rtTA-PupE-Dest plasmid was generated by a Gateway LR clonase reaction (ThermoFisher) between pENTR-SD/D-PupE-rtTA and pLenti-CMV-tight-Hygro-Dest (Addgene). Lentiviral production and infections were carried out as previously described [18].

### Antibodies and Specialized Reagents

Antibodies targeting annexin A1 (21990-1-AP and 66344-1-Ig), ARF6 (20225-1-AP), S100A11 (10237-1-AP and 60024), α-tubulin (11224-1-AP and 66031-1-Ig), ALIX (12422-1-AP), TSG101 (28283-1-AP), syntenin-1 (22399-1-AP), CD81 (66866-1-Ig), CD63 (25682-1-AP), MHC class I (15240-1-AP), and GAPDH were purchased from Proteintech. The rabbit polyclonal β1-integrin antibody (AB1952) was obtained from Millipore, whereas the rat monoclonal β1-integrin antibody (AIIB2) was sourced from the Developmental Studies Hybridoma Bank (DSHB, University of Iowa). Antibodies against β-actin (3700S), total ERK1/2 (9102), phosphorylated ERK1/2 (9101 and 9106S), phosphorylated myosin light chain 2 (Ser19; 3675S), and N-cadherin (14215P) were purchased from Cell Signaling Technology. The Na⁺/K⁺-ATPase α-subunit antibody (sc-48345) was acquired from Santa Cruz Biotechnology, and the Rho-GDI antibody (R26320) was obtained from BD Pharmingen. An additional CD63 antibody (EXOAB-CD63A-1) was purchased from System Biosciences. Directly fluorophore-conjugated mouse antibodies against CD63 (561 nm channel) and CD81 (647 nm channel), utilized for confocal immunofluorescence microscopy, were sourced from Oxford Nanoimaging (ONI). The BAP31 antibody (MA3-002) was purchased from Pierce, and the calreticulin antibody (MA5-15382) was obtained from Invitrogen. Fluorophore-conjugated secondary antibodies (donkey anti-rabbit/mouse/rat Alexa Fluor Plus) were procured from Life Technologies. Fluorophore-conjugated secondary antibodies for dSTORM—Alexa Fluor 647 goat anti-rat (Invitrogen), CF568 donkey anti-rabbit (Biotium), and Atto 488 goat anti-mouse (Sigma)—were utilized. Fluorophore-conjugated phalloidin was employed for F-actin staining. The inhibitor 2-aminoethoxydiphenyl borate (2-APB) was purchased from Millipore Sigma, and the calpain inhibitor Ac-Leu-Leu-Nle-aldehyde (ALLN) was obtained from Cayman Chemical.

### Western blotting

Cells, large extracellular vesicles (L-EVs) or small extracellular vesicles(sEVs) were lysed in buffer containing 10mM Tris-HCl pH 7.5, 150 mM NaCl, 0.5 mM EDTA, 0.1 % SDS, 1% Triton X-100, 1% deoxycholate (all purchased from VWR) and mammalian protease inhibitor cocktail (Millipore Sigma). Triton-insoluble fractions were removed by centrifugation at 15,000 g for 15 minutes. Cleared lysates were quantified by BCA assay (Pierce) and equal amounts of protein were mixed with 4X SDS loading dye, boiled for 5 minutes, and separated by SDS-PAGE. Separated proteins were transferred to a polyvinylidene fluoride (PVDF-FL) membrane (Millipore Sigma) and blocked using 5% nonfat milk in TBS rocking gently at room temperature for 2 hours. Primary and secondary antibody incubations were carried out as recommended by the manufacturers. Western blot membranes were imaged using a LI-COR Odyssey scanner. Densitometric analysis of Western blots was conducted using Fiji. TMV-associated protein levels were normalized to β-actin. Phospho-ERK levels were normalized to total ERK levels, which were previously normalized to α-tubulin.

### Co-immunoprecipitation

LOX cells expressing GFP-tagged annexin A1-WT or annexin A1-S5A were lysed in buffer containing 250 mM sucrose, 20 mM HEPES (pH 7.5), 0.5 mM EDTA and protease inhibitors. Annexin A1-GFP was immunoprecipitated using GFP-Trap magnetic agarose beads (ChromoTek, Proteintech). Parental LOX cells lacking GFP-tagged annexin A1 were processed in parallel as a negative control. Following incubation, the beads were washed three times with wash buffer supplemented with 2 mM CaCl₂, and bound proteins were eluted using SDS sample buffer. Input and immunoprecipitated fractions were subjected to SDS-PAGE and analyzed by western blotting for annexin A1 and S100A11. The extent of S100A11 association was quantified by normalizing the densitometric intensity of co-immunoprecipitated S100A11 to that of immunoprecipitated annexin A1-GFP.

### Cytosolic and membrane fractionation

LOX cells expressing GFP-tagged annexin A1-WT or annexin A1-S5A were subjected to sequential detergent extraction using digitonin and IGEPAL to obtain cytosolic and membrane-enriched fractions, respectively, as previously described [65]. The resulting fractions were subjected to SDS-PAGE and analyzed by western blotting. Fraction enrichment was assessed using GAPDH and Rho-GDI as cytosolic markers and N-cadherin and Na⁺/K⁺-ATPase as membrane markers.

### RNA purification/isolation and TapeStation analysis

Isolated TMVs were suspended in ice-cold TRIzol™ reagent (Invitrogen), and RNA was extracted using the Zymo Research Direct-Zol RNA Mini-Prep Kit according to the manufacturer’s protocol. RNA concentration was measured using the QuantiFluor® RNA System (Promega) on a GloMax® plate reader, following the manufacturer’s instructions. RNA measurements were normalized to the total number of TMVs quantified via flow cytometry. RNA analysis was performed using an automated Agilent 4200 TapeStation electrophoresis system equipped with High Sensitivity RNA ScreenTape technology.

### Immunofluorescence microscopy

Cells or TMVs were plated on glass coverslips, followed by fixation in 2% paraformaldehyde (PFA) (Electron Microscopy Sciences). Coverslips were washed three times with 1X PBS, blocked and permeabilized in 5% bovine serum albumin (BSA), 0.2% Triton X-100, and 0.05% Tween-20 in 1X PBS, followed by incubation with primary antibodies. Coverslips were further processed as previously described [66] and mounted onto glass using ProLong Diamond Antifade Mountant (Thermo Fisher Scientific). Confocal images were acquired with a Leica STELLARIS 8 point-scanning confocal microscope equipped with a 63× oil-immersion objective using LAS X software. Following confocal microscopy imaging, mean fluorescence intensity was measured using ImageJ (Fiji software, Version 2.0.0-rc-69/1.52p). Colocalization analysis of S100A11, β1-integrin, and either ARF6 or annexin A1 in individual TMVs was conducted using Imaris software (version 10.0.1, Oxford Instruments). TMVs were classified as triple-positive when fluorescent signals for all three markers were detected within a single vesicle. The percentage of triple-positive TMVs was calculated relative to the total number of β1-integrin-positive TMVs that also expressed at least one of the other two markers. Additional colocalization analyses of fluorescently labeled TMVs were performed using the EVColoc pipeline of the EVAnalyzer plugin (version 8.2.6) in Fiji [42]. Fluorescent objects were identified in individual channels using the Triangle automatic thresholding algorithm, applying an area filter of 0.031–1.5 µm² and a minimum circularity of 0. The minimum colocalization factor was established at 1%. Triple colocalization was quantified per microscopy field by expressing the number of accepted triple-colocalized fluorescent objects as a percentage of the total number of accepted annexin A1-positive fluorescent objects. For statistical analysis, the mean of the individual microscopy field percentages was calculated for each independent TMV preparation. The graph displays individual microscopy field values, while statistical comparisons were conducted using preparation-level data.

### Direct Stochastic Optical Reconstruction Microscopy (dSTORM) imaging and analysis

Cells were fixed and processed as above using secondary antibodies compatible with STORM imaging. Coverslips were mounted onto 12 µL of freshly made imaging buffer (0.56 mg/mL glucose oxidase, 0.034 mg/mL catalase, 100mM Cysteamine, 5% glucose in PBS) and sealed with nail polish. Images were captured within 2 hours on a Nikon N-STORM microscopy platform by sequential imaging of far red, red, and green channels (with at least 6-8 regions of interests per coverslip) and processed using the Nikon NIS-Elements software. For nearest-neighbor distance analysis, two-color dSTORM localization coordinate tables were exported from Nikon NIS-Elements and analyzed using a Python-based nearest-neighbor distance workflow. This workflow evaluated the spatial distribution of single-molecule localizations of two proteins by calculating the distance using the X, Y and Z coordinates from each localization (protein 1, ARF6) to its closest neighbor (protein 2, calreticulin). The same workflow analysis was applied across all experimental conditions. For each analyzed cell, the percentage of ARF6 localizations for which the nearest calreticulin localization was within 50 nm was calculated as Nearest-Neighbor distance Inclusion percent (NNI%).

### EV isolations

EV isolations were conducted as previously described[18, 43]. Briefly, cells were expanded to reach ∼80% confluency when growth media was replaced with media supplemented with EV-depleted serum (ThermoFisher) for up to 3 days. Conditioned media were collected and subjected to sequential centrifugation to isolate L-EVs and sEVs, followed by further purification via high-resolution iodixanol (Optiprep) gradient centrifugation as previously described [43]. This approach facilitates the separation of EVs from co-isolated non-vesicular material and aggregates. Both large and small EV fractions were assed for presence of marker proteins as described previously [18, 43].

### Flow cytometry

EV samples were analyzed using a micro flow cytometer (Apogee Flow Systems) according to previously established protocols [18]. Calibration gates were established using a mixture of silica beads with diameters of 180, 240, 300, 590, 880, and 1300 nm. TMV particles were quantified within a large-angle light scatter (LALS) window corresponding to the scatter intensities of the 180–1300 nm silica beads. Identical gating criteria were maintained across all comparative experiments. TMV suspensions were diluted 1:10 in phosphate-buffered saline (PBS) prior to flow cytometric analysis, and particle concentrations were adjusted for the dilution factor. Data analysis was performed using Apogee Flow Systems Histogram Software.

### Quantifying TMV protein

Total protein of isolated TMV preparations was determined using a bicinchoninic acid (BCA) assay (Pierce, Thermo Fisher Scientific). Flow cytometry was utilized to quantify TMVs; subsequently, equivalent particle counts from parental and S100A11-KD cells, as well as from annexin A1-WT- and annexin A1-S5A-expressing cells, were used for protein quantification. Additionally, the total TMV protein yield from LOX parental and S100A11-KD cells was determined independently of particle number normalization. TMVs were lysed in the presence of approximately 0.5% Triton X-100. Samples (25 µL) were incubated with 200 µL of BCA working reagent in duplicate at 37°C for 30 min. Absorbance was measured at 560 nm using a GloMax microplate reader (Promega), and protein concentrations were determined using a bovine serum albumin (BSA) standard curve.

### Sulforhodamine B (SRB)-based cell growth assay

LOX cells transduced with either sham-shRNA or S100A11-shRNA were seeded in 96-well plates at a density of 3000 cells per well. At 24, 48, 72, and 96 hours post-seeding, cells were fixed with a 10% trichloroacetic acid solution. 75 µl of 0.4% sulforhodamine B solution in 1% acetic acid was added to each well. Following a one-hour incubation, the wells were rinsed five times with 1% acetic acid, dried, and solubilized in 10 mM Tris for 20 minutes. Absorbance was measured at 554 nm using a plate reader.

### Pupylation-based interaction tagging

LOX cells were coinfected with lentiviral particles encoding pENTR-CMV-ARF6-PafA and pLenti-Hygro-rtTA-PupE-Dest, followed by selection with hygromycin-B and puromycin. To examine pupylation of annexin A1 and S100A11, LOX^_^PafA/PupE cells were seeded in 6-well dishes and treated with 2µg/mL doxycycline to induce bio-PupE expression. Whole cell or TMV lysates were separated by SDS-PAGE followed by western blotting to detect pupylation for annexin A1 and S100A11 proteins.

### Statistics and Reproducibility

Statistical analyses were performed using GraphPad Prism 9.0f or Microsoft Excel (version 16.12). Comparisons between two groups were performed using paired or unpaired two-tailed t-tests, with Welch’s correction, where appropriate. Multiple-group comparisons were performed using one-way analysis of variance (ANOVA) followed by Dunnett’s or Tukey’s multiple comparisons test, where indicated. Šídák’s correction was applied for multiple comparisons where appropriate. Details of statistical tests, sample sizes, independent biological replicates, statistical units and data presentation are provided in the corresponding figure legends. All experiments contained at least 3 biological replicates.

## Data Availability

The data supporting the findings of this study are available within the article and its supplemental information. Additional inquiries should be directed to the corresponding author.

## Author Contributions

DM: Wrote and edited the manuscript, prepared figures, developed the study, formulated methods, executed experiments, collected and analyzed data. ACB: Initial draft, prepared figures, developed the study, formulated methods, executed experiments, collected and analyzed data. AB and VD: Assisted with experimentation and collecting data. HM, CS. AW, and CP: Assisted with STORM imaging and data analysis. AW and CP: Critical reading and editing. JS: Assisted with experimental design, data analysis, critical reading and editing. CDS: Responsible for overall project management including conceptualization, project development, experimental design, data analysis, editing and funding acquisition.

## Acknowledgments

We thank Dr. James Clancy for his assistance during the early stages of this study, Justin Krish Williams (University of California, Berkeley) for helpful comments and insights, Sara Cole at the Notre Dame Integrated Imaging Facility for assistance with utilization of imaging software. ACB was partially supported by a predoctoral fellowship from the Berthiaume Institute for Precision Health at the University of Notre Dame. This work was supported in part by NIH/NIGMS R01GM148708-01 and the Catherine Peachey Fund to CDS.

## Supplementary Information

**Supplementary Figure 1.**
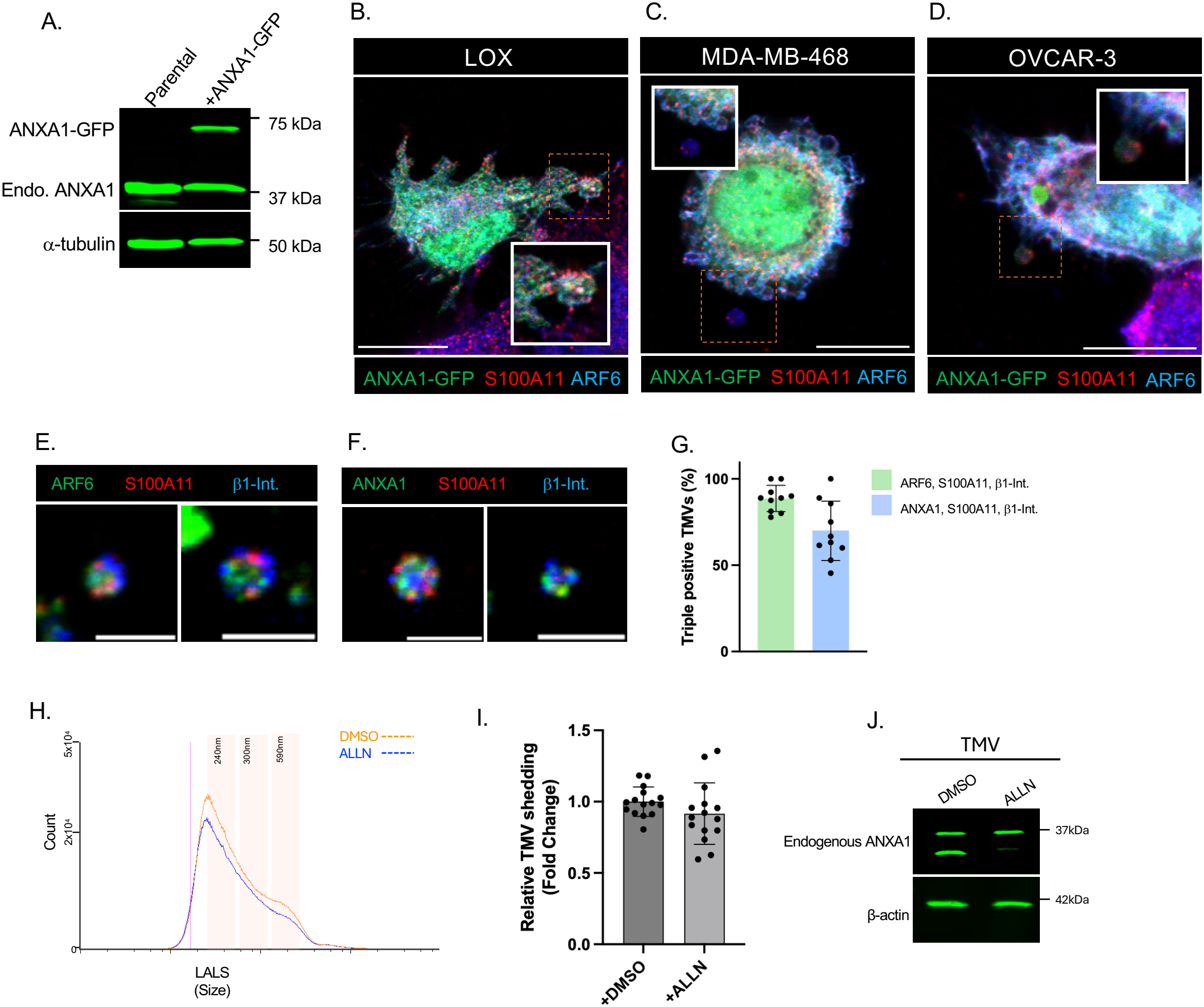
Annexin A1 (ANXA1) expression and localization in tumor cell lines and TMVs. **A.** Western blotting confirmed the expression of ANXA1-GFP in the LOX cell line. **B-D**. Additional scanning confocal microscopy images showing localization of S100A11, ARF6, and ANXA1-GFP in LOX, MDA-MB-468 and OVCAR-3 cell lines. Juxtaposed distribution of these proteins is observed in budding TMVs (inset). Scale bar, 10µm. **E-F.** Isolated TMVs were fixed on poly-l-lysine-coated coverslips and stained for S100A11, ARF6, annexin A1 or β1-integrin as indicated. Scale bar, 1µm. **G**. Quantification of triple colocalization of S100A11, β1-integrin and either ARF6 or annexin A1 in isolated TMVs using Imaris software. The percentage of triple-positive TMVs was calculated relative to the total number of β1-integrin-positive TMVs also positive for at least one of the other two markers. Each data point represents the percentage of triple-positive TMVs within an individual microscopy image. For each marker combination, 10 images across three independent TMV preparations were analyzed, encompassing a total of 110 TMVs for ARF6–S100A11–β1-integrin and 123 TMVs for annexin A1–S100A11–β1-integrin. **H.** TMVs released from LOX cells treated with DMSO vehicle control (orange) or the calpain inhibitor Ac-Leu-Leu-Nle-Aldehyde (ALLN; blue) were analyzed by flow cytometry. A representative histogram displaying the large-angle light-scatter (LALS) distributions is shown. **I.** Relative TMV shedding was quantified by flow cytometry, and particle counts were normalized relative to DMSO-treated cells. **J.** Lysates of TMVs isolated from DMSO- and ALLN-treated LOX cells were analyzed by western blotting for annexin A1 and β-actin. Data in G and I are presented as means ± SD. Each data point in I represents an independent TMV preparation (n = 15). P values were determined using a two-tailed paired t-test (I). The immunoblot in A, J and images in B–F are representative of 3 independent experiments. The histogram in H is representative of 15 independent experiments.

**Supplementary Figure 2.**
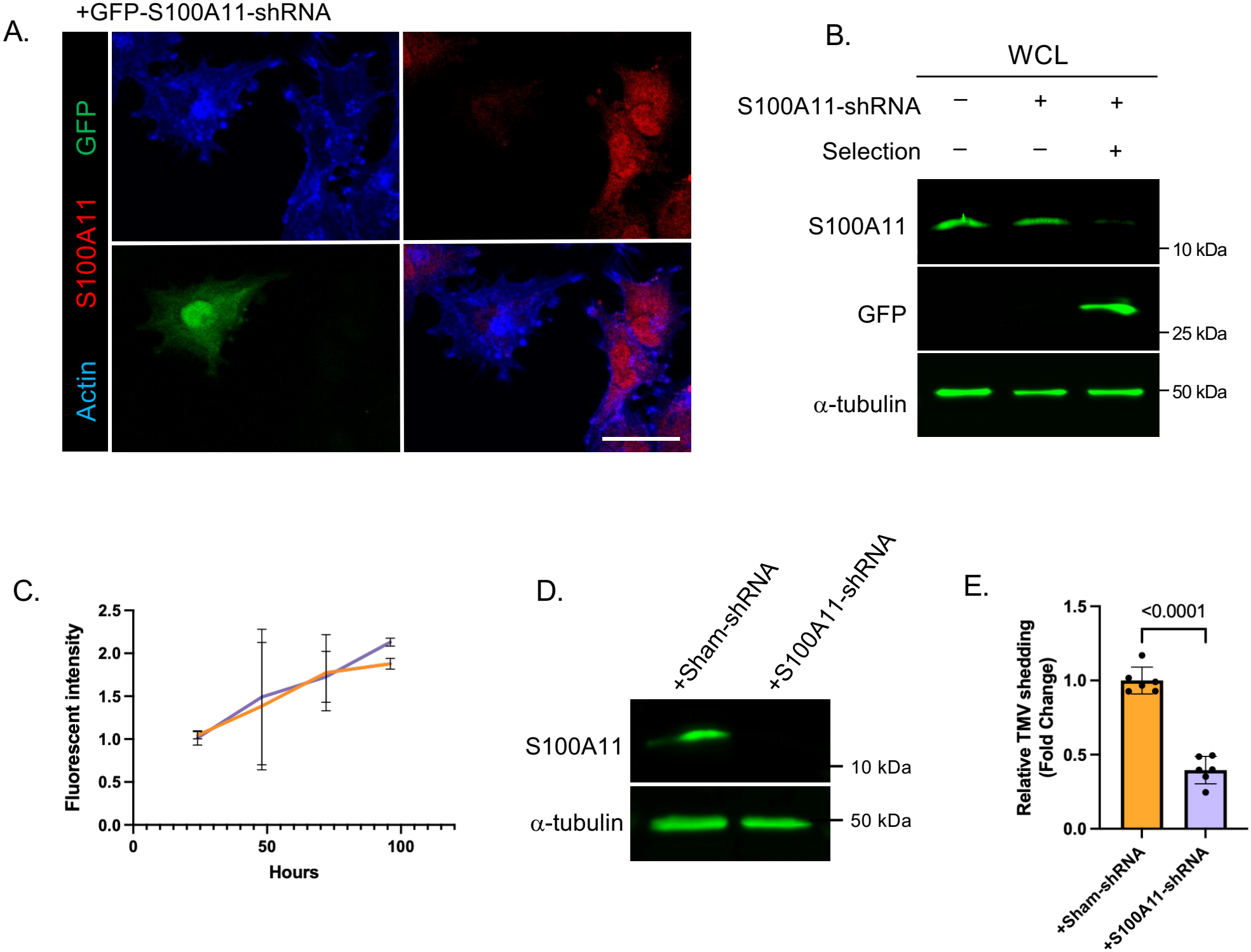
Cellular Knockdown of S100A11. **A.** Transient infection of lentivirus encoding S100A11-shRNA and GFP were imaged by confocal microscopy. S100A11 reduction in cells with GFP expression was observed. Scale bar, 30µm. **B.** Depletion of S100A11 expression in the LOX cell line after selection of infected cells with hygromycin-B. Lysates of infected cells with and without selection were probed for S100A11 by western blotting **C.** LOX cells expressing sham-shRNA (orange) or S100A11-shRNA (purple) displayed indistinguishable growth curves. **D.** S100A11 expression in the MDA-MB-468 cell line after selection of lentiviral-infected cells encoding indicated shRNAs. Western blotting showed loss of S100A11 protein upon expression of S100A11-shRNA. **E.** TMVs isolated from MDA-MB-468 cells expressing sham-shRNA or S100A11-shRNA were quantified by flow cytometry. Particle counts were normalized relative to sham-shRNA-expressing cells. Data in C and E are presented as means ± SD. Each data point in E represents an independent biological replicate (n = 6). Growth curves in C were obtained from 10 [wells/independent cultures]. P values were determined using a two-tailed unpaired t-test (E). The images in A and immunoblots in B and D are representative of 3 independent experiments.

**Supplementary Figure 3.**
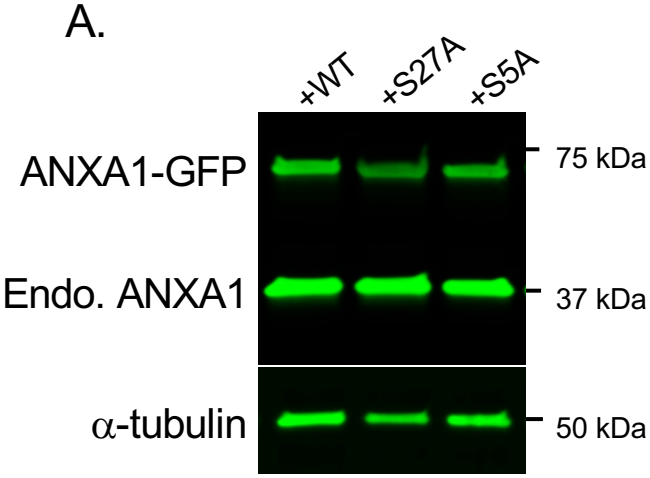
Expression of wild type ANXA1 and ANXA1 mutants in LOX cells. **A.** LOX cell lines were transfected, selected for protein expression, and the wild type (WT) and mutant protein expression was determined by western blotting. The immunoblot is representative of 3 independent experiments.

**Supplementary Figure 4.**
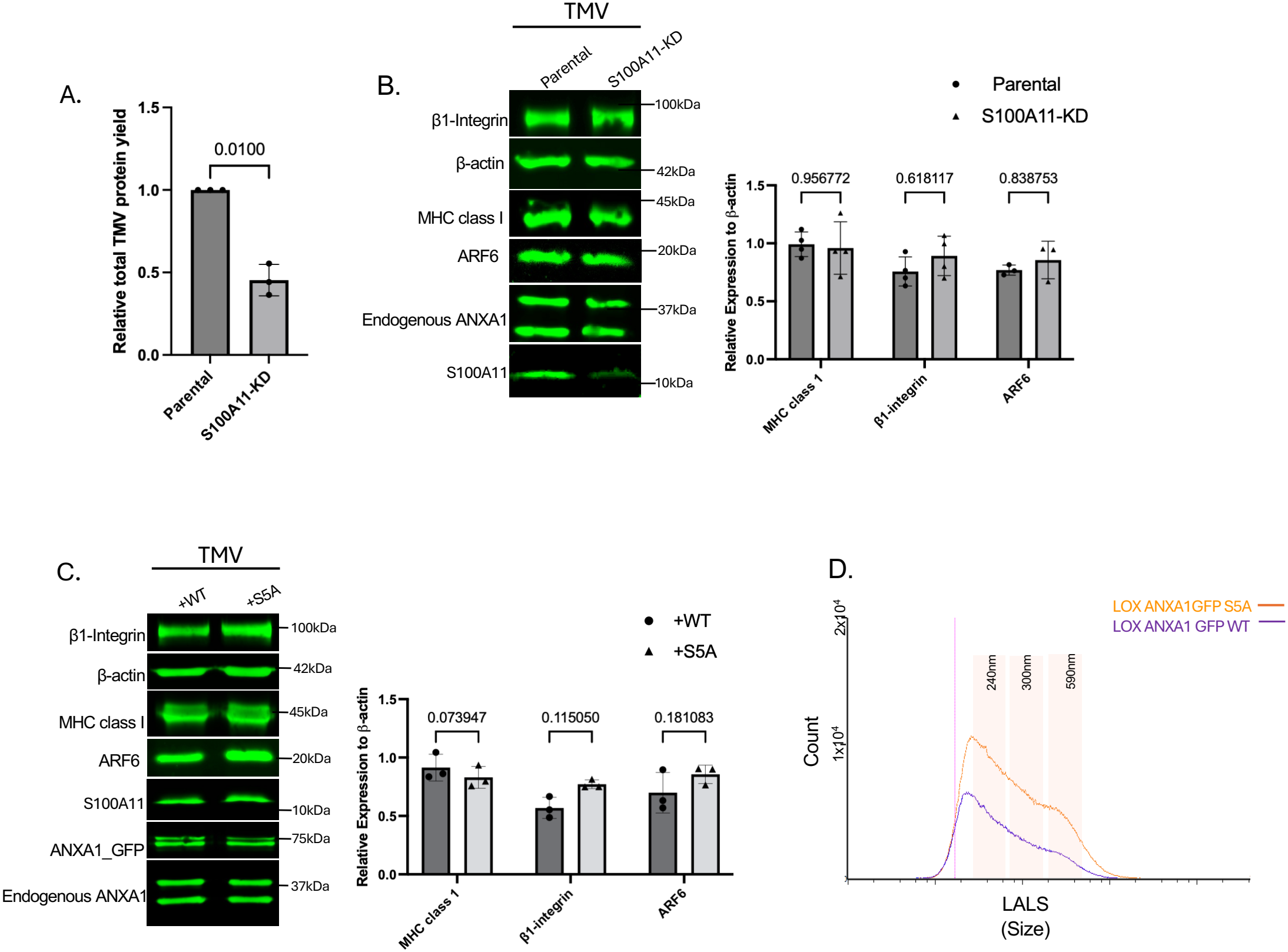
Quantification of TMV protein and particle size distribution. **A.** Quantification of total protein yield from TMVs isolated from LOX parental and S100A11-KD cells using the bicinchoninic acid (BCA) assay, without normalization to particle numbers. **B.** Lysates of equal numbers of TMVs isolated from parental LOX and LOX^S100A11-KD^ were analyzed by western blotting for TMV cargo proteins. Densitometric quantification of the indicated proteins normalized to β-actin is shown. **C.** Lysates of equal numbers of TMVs isolated from LOX cells expressing wild type (WT) annexin A1 or annexin A1-S5A were analyzed by western blotting for TMV proteins. Densitometric quantification of the indicated proteins normalized to β-actin is shown. **D.** Representative flow cytometry histogram displaying the distributions of TMVs isolated from LOX cells expressing annexin A1-WT (purple) or annexin A1-S5A (orange). Silica beads of the indicated diameters were used as light-scatter calibration standards. Data in A–C are presented as means ± SD. Each data point in A, B, C represents an independent biological replicate (n=3). P values were determined using two-tailed paired t-test (A), and a multiple paired t-tests with Šídák’s correction for multiple comparisons (B, C). Immunoblots in B and C are representative of at least 3 independent experiments.

